# *Angiostrongylus cantonensis* fifth-stage larvae Excretory-Secretory Products Induce Presenilin-1-Associated Molecular Changes and Inflammatory Responses in Mouse Astrocytes

**DOI:** 10.64898/2026.11.26.769481

**Authors:** Yi-Hsuan Lin, Chien-Ju Cheng, Shih-Hsin Chang, Yi-Hao Huang, Chyi-Liang Chen, Kuang-Yao Chen

**Author notes:** Corresponding author: Kuang-Yao Chen ^2, 3,^; *E-mail:. Yi-Hsuan Lin ^1^; *E-mail:* Chien-Ju Cheng ^2^; *E-mail:*, Shih-Hsin Chang ^4^; *E-mail:* Yi-Hao Huang ^1^; *E-mail:*, Chyi-Liang Chen ^3^; *E-mail:.

## Abstract

**Background:** Parasite infection may cause significant effects on the immune response in the host brain. Previous studies have demonstrated that excretory-secretory products (ESPs) released by fifth-stage larvae (L_5_) of *Angiostrongylus cantonensis* induce inflammatory responses in mouse astrocytes. However, the underlying molecular mechanisms involved in ESP-induced neuroinflammation remain unclear. Therefore, this study aimed to investigate the molecular mechanisms underlying inflammatory responses in mouse astrocytes following treatment with *A. cantonensis* L_5_ ESPs.

**Methods:** Mouse astrocytes were treated with *A. cantonensis* L_5_ ESPs to investigate changes in the JNK-related inflammatory signaling pathway, including Presenilin-1 (PS1), glycogen synthase kinase-3β (GSK-3β), β-catenin, nuclear factor kappa B (NF-κB), and interleukin-6 (IL-6). Furthermore, the JNK inhibitor – SP600125 was also employed to determine the mechanism between JNK pathway and inflammation induced by *A. cantonensis* L_5_ ESPs.

**Results:** Treatment with *A. cantonensis* L_5_ ESPs showed a significant increase tenses in PS1, GSK-3β, NF-κB, and IL-6, while the expression of β-catenin decreased during post 12 until 24 hours treatment. Furthermore, pretreatment with SP600125 attenuated ESP-induced PS1 and GSK-3β expression, which restored β-catenin expression. These findings suggest that JNK-associated signaling helps regulate PS1-associated molecular responses and inflammatory signaling in astrocytes exposed to *A. cantonensis* L_5_ ESPs.

**Conclusions:** *A. cantonensis* L_5_ ESPs induce an inflammatory response in mouse astrocytes, which is accompanied by JNK-related and GSK-β/β-catenin signaling pathways. Inhibition of JNK signaling attenuates these molecular changes, suggesting that JNK-associated signaling may contribute to parasite-derived ESP-induced inflammation. These findings provide further insight into the molecular interactions between *A. cantonensis* and host astrocytes.

## 1. Background

*Angiostrongylus cantonensis, commonly known as the rat lungworm,* is a nematode that causes severe neurological damage in humans. Humans are accidental hosts that ingest infective third-stage larvae (L3) from contaminated intermediate or paratenic hosts [8]. Following ingestion, L_3_ migrate to the host’s central nervous system (CNS), where they develop into fifth-stage larvae (L_5_). During this process, parasites induce host pathological changes, contributing to inflammatory changes. Severe infection may further lead to eosinophilic meningitis or eosinophil meningoencephalitis [6]. These pathological changes highlight the importance of understanding the interactions between host and parasite.

Astrocytes are essential glial cells in the CNS, which maintain neuronal homeostasis and actively regulate neuroinflammatory responses. After stimulation, activated astrocytes participate in the immune response by producing and secreting inflammatory mediators, including cytokines and chemokines, which may influence neurons, microglia, and epithelial cells in the CNS [3, 20]. Furthermore, astrocytes may also interact with other immune cells in the brain, including CD4+T cells and CD8+ T cells [2, 11]. However, prolonged astrocyte activation may also disrupt CNS homeostasis or further contribute to neurological dysfunction and tissue injury. Therefore, understanding how parasite-derived molecules regulate astrocyte activation and inflammatory mediators in the host is important for elucidating the mechanisms underlying cerebral angiostrongyliasis.

Excretory-secretory products (ESPs) released by helminths contain diverse functional molecules, including proteins, lipids, glycans, and nucleic acids, that actively modulate host cellular and immune responses. These parasite-derived molecules serve as important mediators of host-parasite interactions and can also influence inflammatory activation in cells. Previous study indicated that the expression of NF-κB and IL-6 were significantly upregulated in astrocytes following *A. cantonensis* L_5_ ESPs treatment [5]. Nevertheless, the molecular mechanisms through which *A. cantonensis* L_5_ ESPs regulate astrocyte inflammatory responses remain incompletely understood.

The JNK signaling pathway has been implicated in astrocyte activation, inflammatory cytokine production, and neuronal injury under pathological conditions [16, 17, 22]. Furthermore, this signaling pathway also interacts with nuclear factor kappa B (NF-κB), which also is a key transcriptional regulator of inflammatory gene expression, contributing to the production of pro-inflammatory mediators [13]. Interleukin-6 (IL-6) is an important inflammatory cytokine that can be produced and released by activated astrocytes and may influence the inflammatory microenvironment of the CNS. Dysregulated IL-6 production has been associated with various neurological inflammatory conditions [19]. Therefore, investigating JNK-associated signaling and its involvement in astrocytic inflammatory mediator production may provide further insight into parasite-induced neuroinflammation.

Presenilin-1 (PS1) is best known as a multifunctional transmembrane protein and a catalytic component of γ-secretase involved in amyloid precursor protein processing. In previous studies, PS1 has been indicated in several cellular process, including neuroinflammatory regulation, synaptic function, and neuronal survival [7, 15, 21]. Furthermore, PS1 is also associated with multiple intracellular signaling pathways, such as: Wnt/β-catenin and NF-κB, which are involved in cellular homeostasis, inflammatory regulation, and neuronal function. In our previous study, we identified several parasite-derived microRNAs from *A. cantonensis* L_5_ ESPs. Amog bioinformatics data, AcNOVEL31 miRNA was predicted to target PS1 and associated to Wnt/β-catenin signaling in mouse astrocytes [4]. These findings suggest that parasite-derived molecules including ESPs may modulate host-parasite cell interaction through PS1-associated mechanisms.

Therefore, we hypothesized that *A. cantonensis* L_5_ ESPs induce astrocytic inflammatory responses through JNK-associated signaling involving PS1 and downstream inflammatory pathways. This study aimed to elucidate the involvement of JNK-associated PS1 signaling in parasite-induced astrocytic inflammation and provide further insight into the potential contribution of astrocytes to neuroinflammatory processes during cerebral angiostrongyliasis.

## 2. Materials and methods

### 2.1 Ethics statement

All procedures involving experimental animals and their care were reviewed and approved by the Chang Gung University Institutional Animal Care and Use Committee (IACUC) and followed the guidelines for Laboratory Animal Facilities and Care (The Council of Agriculture. Executive Yuan, ROC). Animals were housed in plastic cages and provided with food and water ad libitum. Experimental animals were euthanized via isoflurane inhalation (3% (v/v), 1mL/min), in strict accordance with the American Veterinary Medical Association (AVMA) Guidelines for the Euthanasia of Animals

### 2.2 Preparation of L_5_ excretory/secretory products (ESPs) of *A. cantonensis*

The fifth-stage larvae (L_5_) of *A. cantonensis* were isolated from the brains of infected SD rats. Larvae were washed three times with normal saline, phosphate-buffered saline (PBS), and RPMI medium supplemented with a high concentration of antibiotic–antimycotic solution (Sigma-Aldrich). After washing, L_5_ larvae were incubated in serum-free RPMI medium at 37°C in a humidified atmosphere containing 5% CO₂. The excretory/secretory products (ESPs) of L_5_ were collected at 24, 48, 96, and 120 h and subsequently concentrated using a 0.22 μm centrifugal filter unit (Amicon Ultra-15, Merck Millipore). The collected ESPs were then used for astrocyte treatment.

### 2.3 Mouse astrocyte cell culture

The mouse astrocyte cell line CRL2535 was obtained from American Type Culture Collection (Manassas, VA, USA). The cells were cultured in Dulbecco’s modified Eagle’s medium/F-12 (DMEM/F-12; Corning) supplemented with 10% fetal bovine serum (FBS; Gibco). Cells were maintained in poly L-lysine-coated culture flasks at 37°C in a humidified incubator with 5% CO₂.

### 2.4 Treatment and inhibition experiments

Mouse astrocytes were cultured in DMEM supplemented with fetal bovine serum (FBS) and antibiotic–antimycotic solution. Cells were treated with 250 μg/mL *A. cantonensis* L_5_ ESPs for 24 h. For inhibition experiments, cells were pretreated with SP600125 (MedChemExpress) for 2 h and treated with 250 μg/mL *A. cantonensis* L_5_ ESPs until 24h.

### 2.5 RNA extraction and quantitative real-time PCR (qRT-PCR)

Total RNA was isolated using TRIzol® reagent according to the manufacturer’s instructions. The extracted RNA was subsequently reversed transcribed into complementary DNA (cDNA) using the iScript cDNA Synthesis Kit (Bio-Rad). Quantitative real-time PCR (qRT-PCR) was conducted using iQ™ SYBR® Green Supermix (Bio-Rad). Each 20-μL reaction contained 1 μg of cDNA, SYBR Green Supermix, and forward and reverse primers at a final concentration of 0.5 μM each. The primer sequences used in this study are listed below:PS1, F: 5′-TGGGCATGGAGATTTACCCG-3′; R: 5′-GTGACAGGGGTGAGGTTTGT-3′ GSK-3β, F: 5′-TTGGACAAAGGTCTTCCGGC-3′; R: 5′-AAGAGTGCAGGTGTGTCTCG-3′ β-catenin, F: 5′-AGATGCCCTTCGATGCCAAC-3′; R: 5′-CCCTGTTTTCGTCATTGTCCTG-3′ NF-κB, F: 5′-GACATGGTGGTTGGCTTTGC-3′; R: 5′-CCCTAATACACGCCTCTGTCATC-3′ IL-6, F: 5′-GGGACTGATGCTGGTGACAA-3′; R: 5′-TCAGAATTGCCATTGCACAAC-3′ GAPDH, F: 5′-TGTGTCCGTCGTGGATCTGA-3′; R: 5′-GATGCCTGCTTCACCACCTT-3′

### 2.6 Enzyme-linked immunosorbent assay (ELISA)

The levels of IL-6 in the cell culture medium from different treatment groups were measured using ELISA kits (Elabscience, E-UNEL-M0112) according to the manufacturer’s instructions.

### 2.7 Western blot analysis

Protein samples were mixed with 5× sample buffer and heated at 95°C for 5 min. Proteins were separated by 12% SDS-PAGE and transferred to polyvinylidene difluoride (PVDF) membranes using a Mini Trans-Blot system (Bio-Rad, USA).

The transferred membranes were blocked with 5% bovine serum albumin (BSA) in Tris-buffered saline containing 0.1% Tween-20 (TBST) and subsequently incubated overnight at 4°C with the following primary antibodies: mouse anti-PS1 (Santa Cruz Biotechnology, #sc-365450, 1:250), rabbit anti-phospho-GSK-3β (Ser9) (Cell Signaling Technology, #9322, 1:1,000), rabbit anti-β-catenin (Cell Signaling Technology, #9562, 1:1,000), rabbit anti-NF-κB (Boster Biotech, #PB9150, 1:1,000), rat anti-IL-6 (Proteintech, #83795-7-RR, 1:1,000), and mouse anti-β-actin (Proteintech, #60008-I-Ig, 1:10,000). All primary antibodies were diluted in TBST. After washing with TBST, the membranes were incubated for 45 min with the corresponding horseradish peroxidase (HRP)-conjugated secondary antibodies: goat anti-rabbit IgG (Sigma-Aldrich, A0545, 1:10,000), rabbit anti-mouse IgG (Sigma-Aldrich, A3562, 1:10,000), and goat anti-rat IgG (Jackson ImmunoResearch, AB_2338090, 1:10,000), as appropriate. All secondary antibodies were diluted in TBST. Protein bands were visualized using enhanced chemiluminescence (ECL) reagents and detected using the ChemiDoc™ XRS+ System (Bio-Rad). Band intensities were quantified using the ImageJ software.

### 2.8 Statistical analysis

For cell culture studies, each independent experiment (replicate) served as the experimental unit Statistical analyses were performed using GraphPad Prism 9.0 (GraphPad Software, USA). One-way ANOVA was used as appropriate. Data are presented as mean ± S.E.M. Differences were considered statistically significant at P < 0.05.

## 3. Results

### 3.1 *A. cantonensis* L_5_ excretory-secretory products induce PS1/GSK-3β/β-catenin signaling in mouse astrocytes

To determine whether *A. cantonensis* L_5_ excretory-secretory products (ESPs) modulate inflammatory signaling in astrocytes, mouse astrocytes were treated with *A. cantonensis* L_5_ ESPs for 250 μg/ml for 0-24h. Quantitative real-time PCR analysis revealed that the mRNA expression levels of PS1 and GSK-3β were significantly increased at 12 and 24 h post-treatment, whereas β-catenin expression was significantly decreased at the same time points (Fig. 1a, b, and c). these data demonstrate that *A. cantonensis* L_5_ ESPs induced PS1 and GSK-3β while β-catenin was restored.

**Figure 1.**
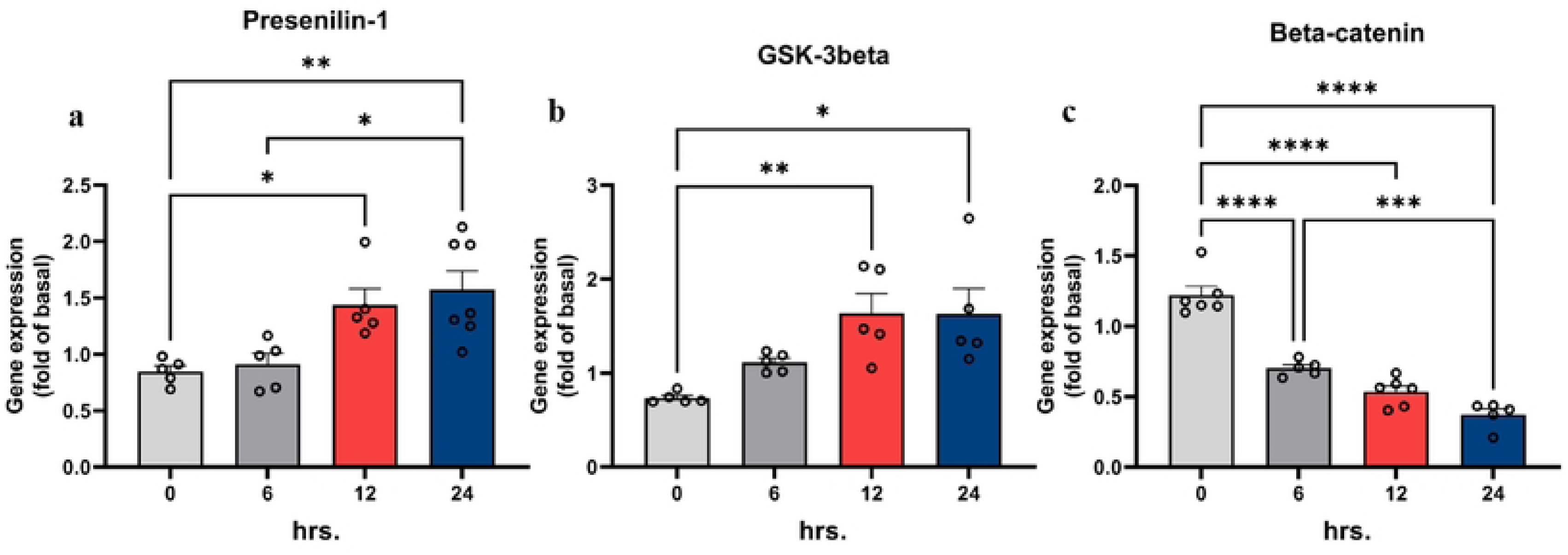
*A. cantonensis* L_₅_ excretory-secretory products induce Presenilin-1-associated signaling in mouse astrocytes. Astrocytes were treated with 250 µg/mL ESPs at indicated time points. **(a–c)** Quantitative RT-PCR was employed to assess the mRNA expression levels of PS1–related signaling pathway, including PS1, GSK-3β, and β-catenin. Data represent 3–5 independent experiments. Statistical analysis was performed using one-way ANOVA. Data are presented as mean ± S.E.M.; *p < 0.05, **p < 0.01, ***p < 0.001, ****p < 0.0001.

### 3.2 *A. cantonensis* L_5_ ESPs exposure increases inflammatory gene expression in mouse astrocytes

In addition, inflammatory mediators were significantly elevated following ESPs exposure. NF-κB and IL-6 expression levels were upregulated as early as 12 h after treatment (Fig. 2a and b). These findings demonstrate that *A. cantonensis* L_5_ ESPs induce inflammatory responses in mouse astrocytes, accompanied by altered expression of PS1-associated signaling molecules and inflammatory mediators. These results indicate that *A. cantonensis* L_5_ ESPs stimulate inflammatory gene expression in mouse astrocytes. Together with the alterations in PS1, GSK-3β, and β-catenin expression, these findings suggest an association between PS1-related molecular changes and ESP-induced inflammatory responses in astrocytes.

**Figure 2.**
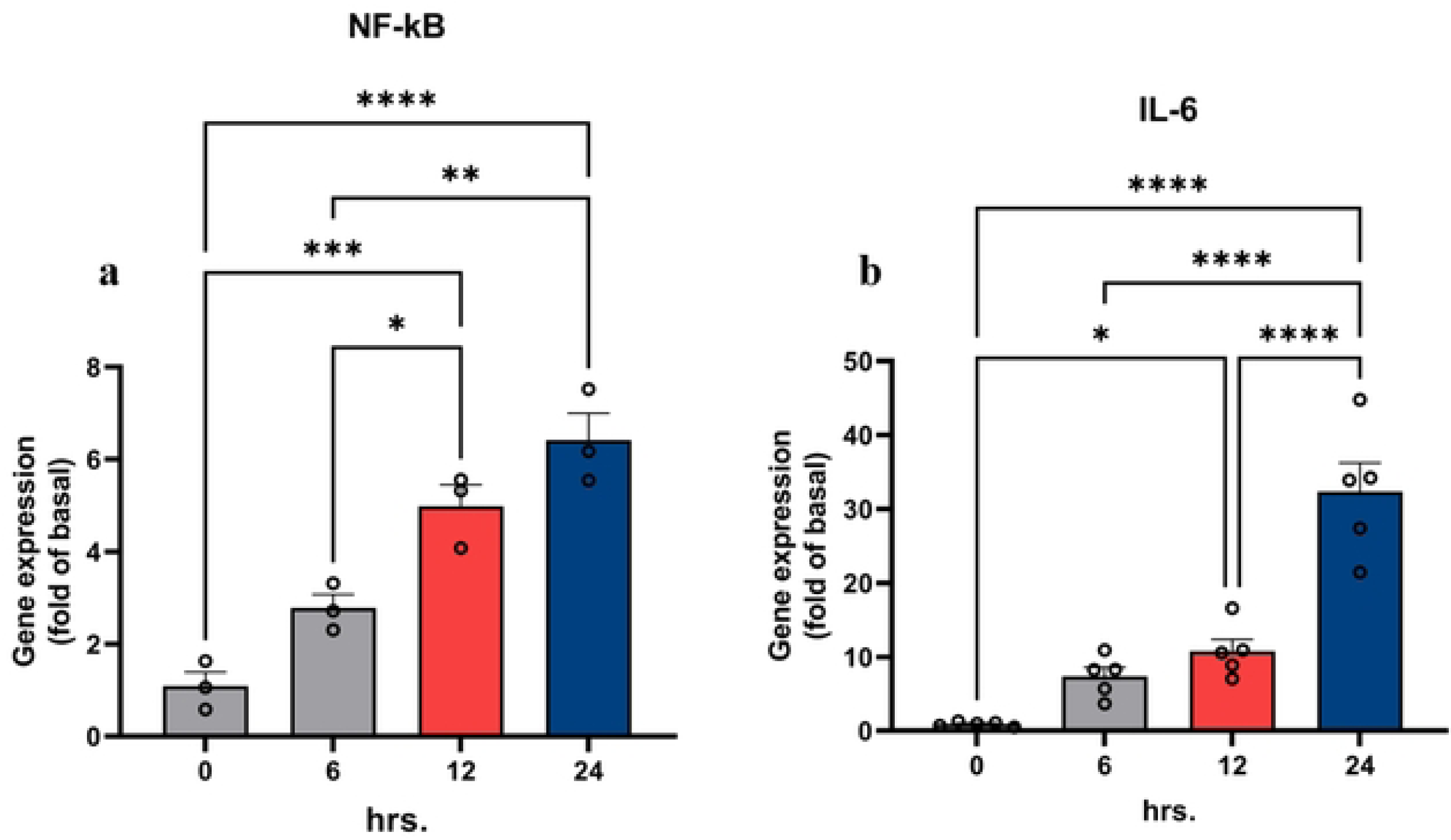
*A. cantonensis* L_₅_ excretory-secretory products induce inflammation-associated molecular responses in mouse astrocytes. Astrocytes were treated with 250 µg/mL ESPs for the indicated time periods. **(a,b)** Quantitative RT-PCR was used to evaluate the mRNA expression levels of inflammation-related genes. Data represent 3–5 independent experiments. Statistical analysis was performed using one-way ANOVA. Data are presented as mean ± S.E.M.; *p < 0.05, **p < 0.01, ***p < 0.001, ****p < 0.0001.

### 3.3 SP600125 attenuates *A. cantnensis* L_5_ ESPs-induced PS1-associated gene expression changes in mouse astrocytess

To examine the involvement of JNK-associated signaling in *A. cantonensis* L_5_ ESPs-induced molecular responses, mouse astrocytes were pretreated with the JNK inhibitor SP600125 before exposure to *A. cantonensis* L_5_ ESPs. The results demonstrated that SP600125 treatment significantly attenuated the *A. cantonensis* L_5_ ESPs-induced increase in PS1 mRNA expression (Fig. 3a). Consistently, Western blot analysis revealed that SP600125 significantly reduced the elevated PS1 protein levels induced by L5 ESP exposure (Fig. 4a). Similarly, the elevated GSK-3β mRNA expression observed following *A. cantonensis* L_5_ ESPs exposure was significantly reduced in SP600125-pretreated cells (Fig. 3b). At the protein level, GSK-3β expression showed a decreasing trend following SP600125 treatment (Fig 4b). Conversely, SP600125 significantly restored β-catenin mRNA expression compared with cells treated with *A. cantonensis* L_5_ ESPs alone (Fig. 3c). However, β-catenin protein levels also showed a decreasing trend following SP600125 treatment, without reaching statistical significance (Fig 4c). These findings suggest that JNK-associated signaling is involved in regulating PS1 expression and PS1-associated GSK-3β/β-catenin molecular responses in astrocytes following exposure to *A. cantonensis* L_5_ ESPs.

**Figure 3.**
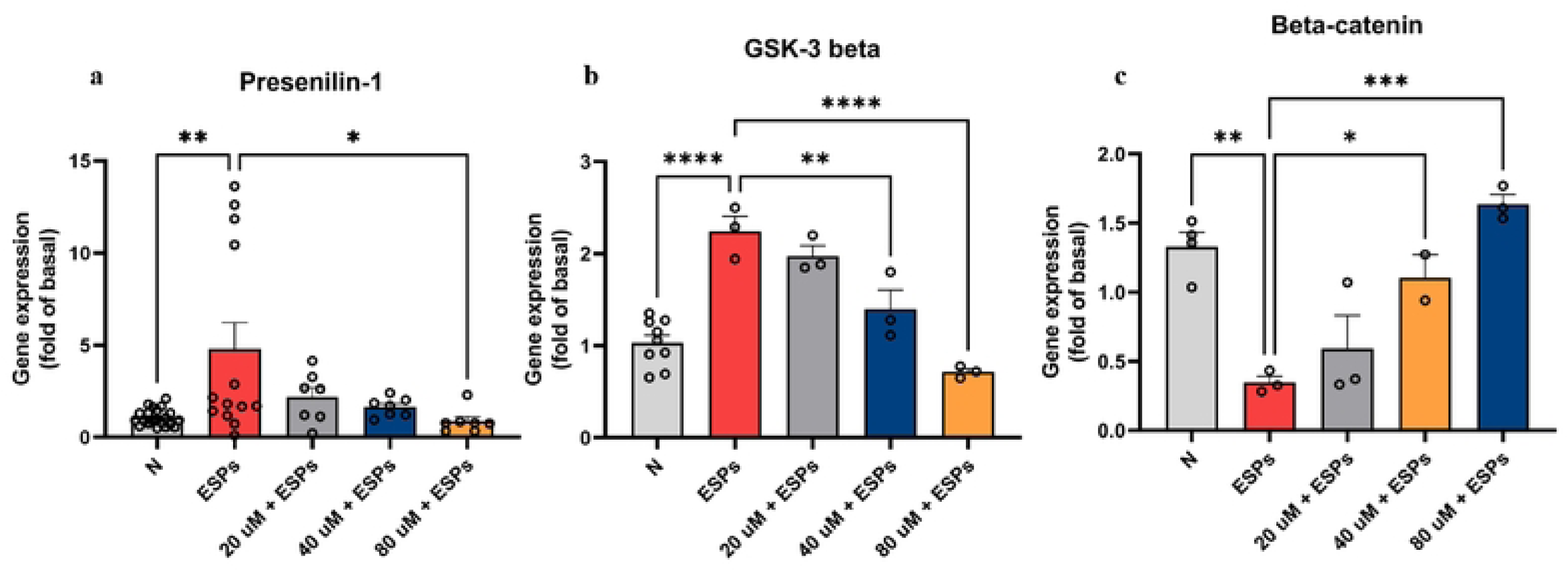
SP600125 modulates Presenilin-1-associated inflammatory signaling in mouse astrocytes. Astrocytes were treated with SP600125 at the indicated concentrations. Quantitative RT-PCR was performed to assess the mRNA expression levels of **(a)** PS1, **(b)** GSK-3β, and **(c)** β-catenin. Data represent 3–5 independent experiments. Statistical analysis was performed using one-way ANOVA. Data are presented as mean ± S.E.M.; *p < 0.05, **p < 0.01, ***p < 0.001, ****p < 0.0001.

**Figure 4.**
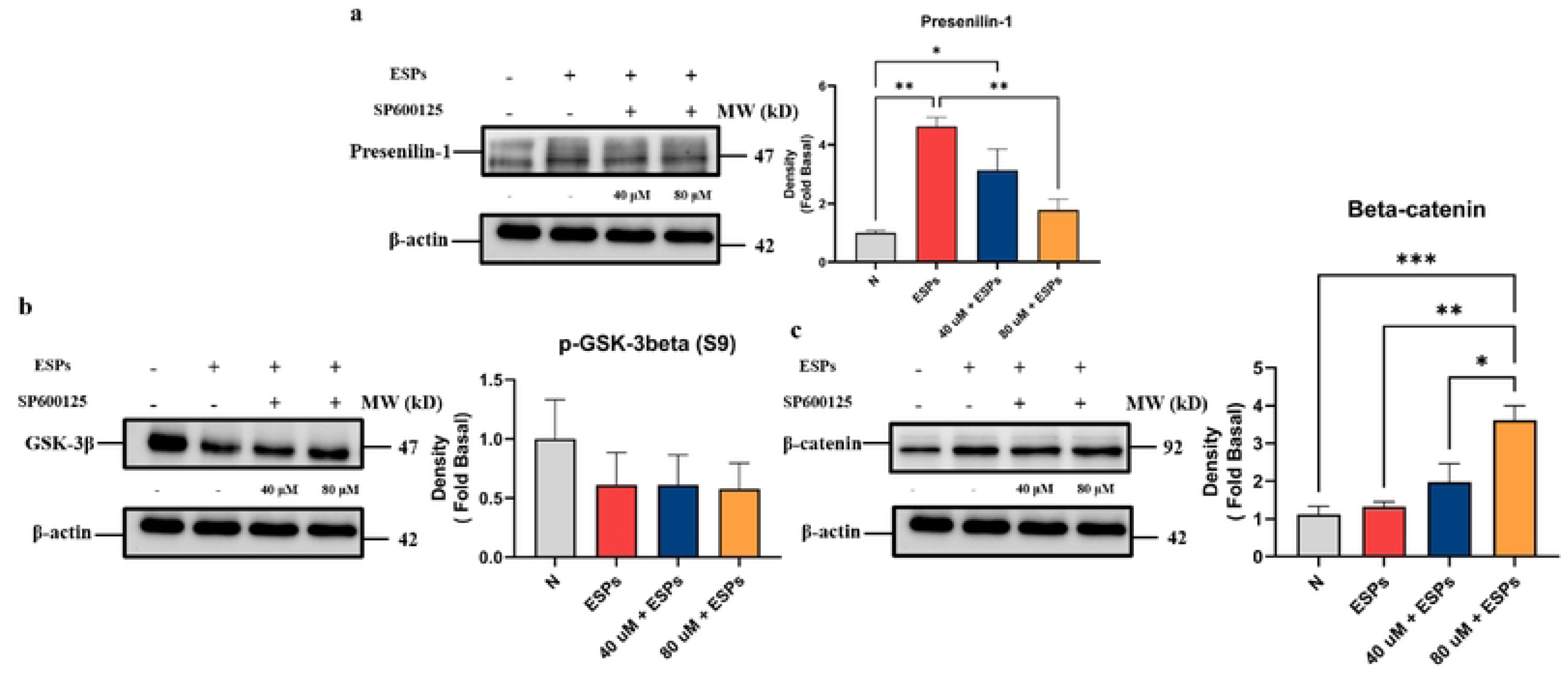
Effects of SP600125 on PS1-associated and inflammation-related protein expression in mouse astrocytes. Astrocytes were treated with SP600125 at the indicated concentrations before exposure to *A. cantonensis* L₅ ESPs. Western blot analysis was performed to evaluate the protein levels of **(a)** PS1, **(b)** GSK-3β, **(c)** β-catenin. Data represent 3–5 independent experiments. Statistical analysis was performed using one-way ANOVA. Data are presented as mean ± S.E.M.; *p < 0.05, **p < 0.01, ***p < 0.001.

### 3.4 SP600125 reduces *A. cantnensis* L_5_ ESPs-induced inflammatory gene expression in association with decreased PS1 expression

To further determine whether inhibition of JNK-associated signaling affects ESPs-induced inflammatory responses, NF-κB and IL-6 mRNA expression levels were examined following SP600125 pretreatment. Compared with cells exposed to *A. cantonensis* L_5_ ESPs alone, SP600125-pretreated astrocytes exhibited significantly reduced NF-κB and IL-6 mRNA expression (Fig 5a and b). Consistently, ELISA analysis revealed a significant reduction in extracellular IL-6 concentrations in the culture supernatants of SP600125-pretreated cells compared with cells exposed to L5 ESPs alone (Fig. 5c). At the protein level, NF-κB and IL-6 expression also showed decreasing trends following SP600125 treatment, (Fig 5d and e). Notably, these reductions in inflammatory gene expression were accompanied by decreased PS1 mRNA and protein levels in SP600125-treated cells. These findings indicate that inhibition of JNK-associated signaling attenuates PS1-associated molecular changes and inflammatory responses in *A. cantonensis* L_5_ ESPs-stimulated astrocytes. Collectively, the results support the involvement of JNK-associated signaling in regulating PS1-associated responses and inflammatory gene expression following *A. cantonensis* L_5_ ESPs exposure.

**Figure 5.**
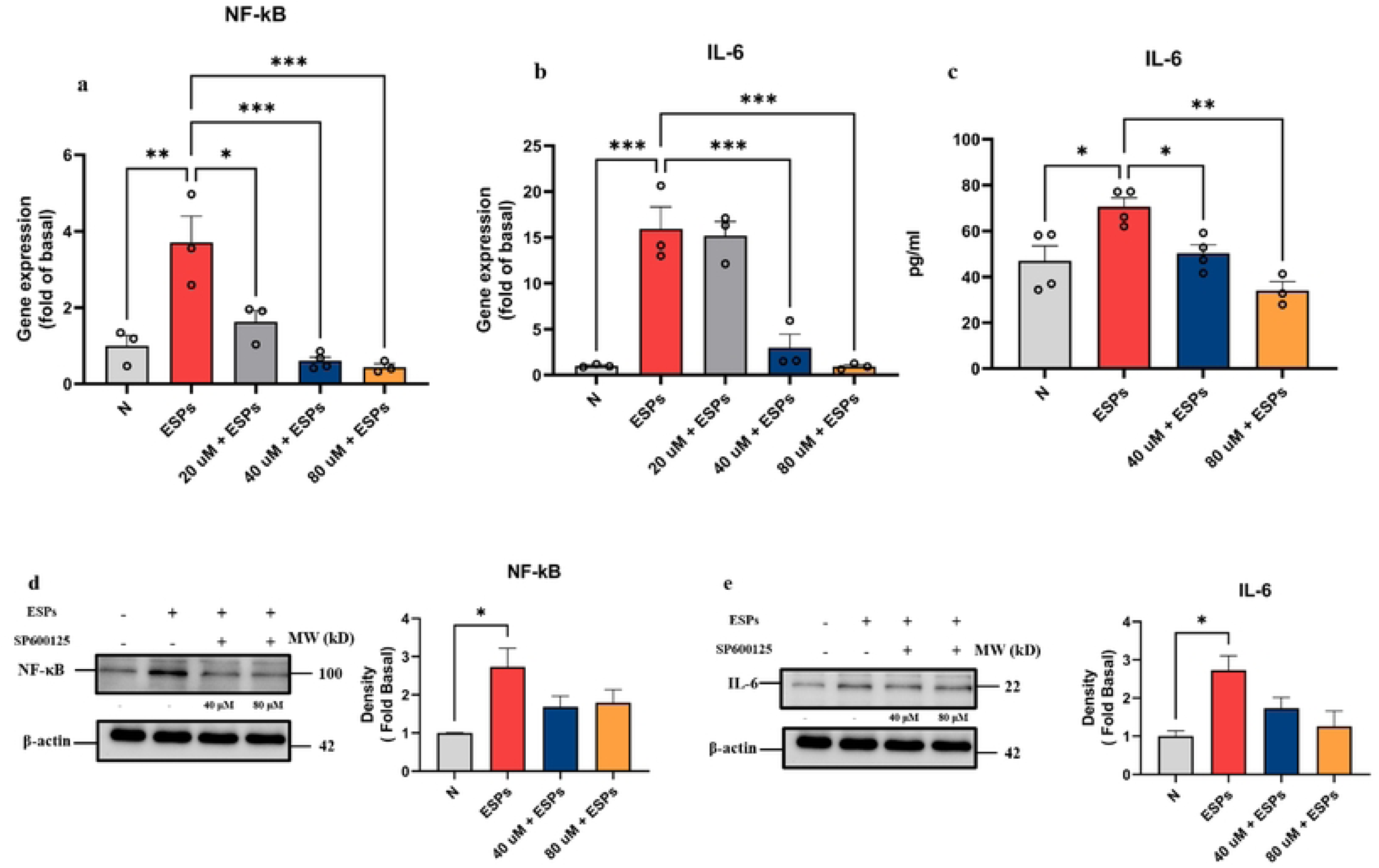
SP600125 attenuates *A. cantonensis* L_₅_ ESPs-induced inflammatory responses in mouse astrocytes. Astrocytes were pretreated with SP600125 before exposure to L5 ESPs. Quantitative real-time PCR (qRT-PCR) was performed to assess the mRNA expression levels of **(a)** NF-κB and **(b)** IL-6. **(c)** Extracellular IL-6 concentrations in cell culture supernatants were measured using ELISA. Western blot analysis was performed to evaluate the protein levels of **(d)** NF-κB and **(e)** IL-6. Data represent 3–5 independent experiments. Statistical analysis was performed using one-way ANOVA. Data are presented as mean ± S.E.M.; *p < 0.05, **p < 0.01, ****p < 0.0001.

## 4. Discussion

The present study investigated the molecular expression of mouse astrocytes following exposure to *Angiostrongylus cantonensis* fifth-stage larvae (L_5_) derived excretory-secretory products (ESPs), with particular emphasis on JNK-associated Presenilin-1 (PS1) signaling and inflammatory gene expression. Our findings indicated that *A. cantonensis* L_5_ ESPs exposure increased the gene expression of PS1 and GSK-3β, while decreasing β-catenin expression in mouse astrocytes. Furthermore, the expression of inflammatory genes, including NF-κB and IL-6 were significantly elevated. Notably, pharmacological inhibition of JNK signaling using SP600125 attenuated these *A. cantonensis* L_5_ ESPs-induced molecular changes, reducing PS1, GSK-3β, NF-κB, and IL-6 expression while restoring β-catenin expression. Collectively, these findings suggest that JNK-associated signaling is involved in the regulation of PS1-associated molecular responses and inflammatory gene expression in astrocytes following exposure to *A. cantonensis* L_5_ ESPs.

Astrocytes are the most abundant glial cell in the central nervous system (CNS) and play essential roles in maintaining neuronal function, regulating synaptic activity supporting the blood-brain barrier, and maintaining the local CNS microenvironment. Beyond these homeostatic functions, astrocytes actively participate in immune regulation and neuroinflammation in response to pathogen infections and tissue injury [12, 18]. During cerebral angiostrongyliasis, the presence and development of *A. cantonensis* L_5_ within the CNS are associated with inflammatory responses and neurological damage [9, 10]. Parasite-derived ESPs contain several functional molecules which are important mediators in modulating host-parasite interactions. In the present study, mouse astrocytes exposure to *A. cantonensis* L_5_ ESPs significantly increased NF-κB and IL-6 expression, indicating that parasite-derived products can directly stimulate inflammatory gene expression in these cells. These findings highlight astrocytes as key factor to parasite-derived stimulation and suggest their potential contribution to the inflammatory microenvironment during cerebral angiostrongyliasis.

An important finding of this study was the alteration of PS1-associated molecular responses following *A. cantonensis* L_5_ ESPs exposure. PS1 is a multifunctional transmembrane protein and a catalytic component of the γ-secretase complex. In addition to its role in protein processing, PS1 has been associated with Wnt/β-catenin signaling and the regulation of various cellular processes. Previous study has indicated that PS1 may influence β-catenin stability and downstream signaling through interactions with components of the Wnt pathway [1]. Consistent with these findings, our results demonstrated increased PS1 and GSK-3β expression accompanied by β-catenin decreased level in ESP-treated mouse astrocytes.

The effects of SP600125 further involved in JNK-associated signaling in these responses. In the present study, SP600125 significantly attenuated the expression of PS1 and GSK-3β while restoring β-catenin. Importantly, SP600125 further reduced NF-κB and IL-6 expression in *A. cantonenesis*-L_5_ ESPs-stimulated mouse astrocytes. The simultaneous reduction of PS1 and inflammatory gene expression suggests a potential relationship between JNK-associated signaling, PS1-associated molecular responses, and astrocytic inflammation. These findings further indicated that JNK-associated signaling may contribute to the molecular responses of astrocytes following exposure to *A. cantonensis* L_5_ ESPs.

The inflammatory response of mouse astrocytes played an important role in cerebral angiostrongyliasis [5]. Astrocytes-derived inflammatory mediators can potentially affect other CNS cells and contribute to the regulation of brain inflammatory responses. In particular, IL-6 acts as a critical role in immune regulation and cellular communication in the CNS [14]. The increased IL-6 expression observed in this study suggests that *A. cantonensis* L_5_ ESP-stimulated astrocytes may contribute to the inflammatory microenvironment during infection. However, whether this transcriptional increase results in enhanced extracellular IL-6 secretion and subsequent effects on other CNS cell populations remains to be determined.

In conclusion, *A. cantonensis* L_5_ ESPs alter PS1-associated GSK-3β/β-catenin gene expression and induce inflammatory gene expression in mouse astrocytes. The attenuation of these responses following JNK inhibition suggests that JNK-associated signaling participates in the regulation of parasite-induced astrocytic responses. These findings highlight the importance of astrocytes in host– parasite interactions and provide insight into the potential involvement of PS1-associated molecular mechanisms in astrocytic inflammation during *A. cantonensis* infection.

## 5. Conclusion

In conclusion, this study demonstrated that *A. cantonensis* L_5_ ESPs induce inflammatory expression in mouse astrocytes, accompanied by alterations in PS1-associated GSK-3β/β-catenin signaling. Inhibition of JNK signaling by using SP600125 attenuated these molecular changes and reduced the expression of inflammatory response, including NF-κB and IL-6. These findings suggest that JNK-associated signaling is involved in the regulation of PS-1 associated molecular responses and astrocytic inflammation following to parasite-derived ESPs. This study highlights the importance of astrocyte in host-parasite interactions and provides new insights into the potential molecular mechanisms underlying *A. cantonensis*-induced neuroinflammation.

